# OBiWalk: Learning specific signaling interaction networks from a diffusion-based model using phosphoproteomic data

**DOI:** 10.64898/2026.12.24.776624

**Authors:** Jeremie Perrin, Christiane Oddou, Olivier Destaing, Christine Brun

## Abstract

**Motivation:** How does the intracellular content process signaling information? We model how perturbations propagate from a signaling element through an interaction network with a modified Random Walk with Restart (RWR).

**Results:** The Optimally Biased Random Walk (OBiWalk) computes the optimal interaction probabilities to propagate signal from activated SRC kinase to its phospho-targets, using (i) a phosphoproteomics dataset from optogenetic activations of SRC leading to distinct phenotypes (lamellipodia or invadosome), and (ii) a protein-protein interaction network. RWR is formulated as a linear program that learns interactomic-edge weights best matching the phosphorylation intensities of the network’s nodes. OBiWalk retrieves condition-specific signaling networks leading to differentially phosphorylated targets. Obtained networks share a common core surrounded by condition-specific interactions, suggesting that the SRC decision-making specificity lies at the interface of common and specific network parts.

**Availability:** OBiWalk Python sources are available at https://github.com/TAGC-NetworkBiology/OBiWalk and in a ready-to-use Jupyter Docker image at https://doi.org/10.5281/zenodo.14228563.

**Supplementary information:** Supplementary Material is available at *Bioinformatics* online.

**Graphical Abstract:** 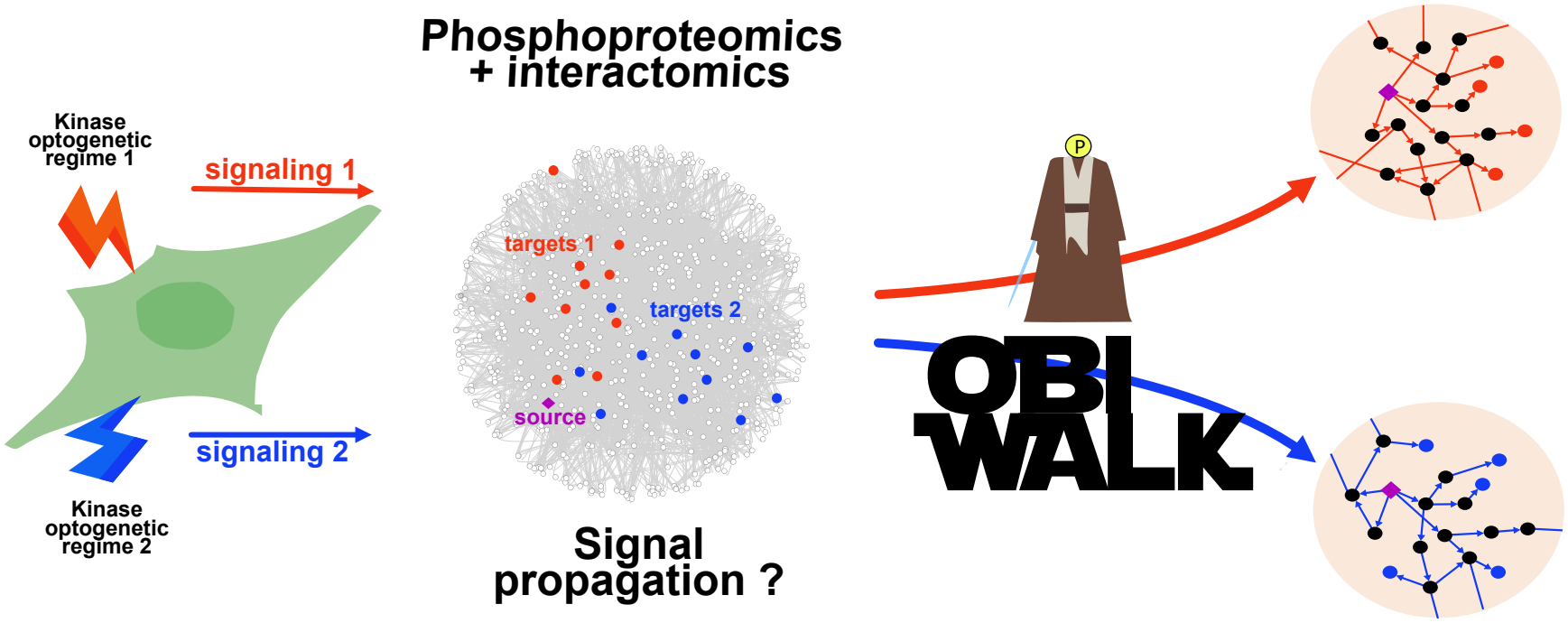

## 1. Introduction

Understanding how the extracellular environment reorganizes the intracellular content, which is a heterogeneous and crowded mix of biomolecules, to transfer information is a major challenge in cell signaling. In a systems biology perspective, cellular information processing arises from the interplay between receptors and intracellular signaling proteins, leading to dynamic reorganization of biochemical states and biomolecular complexes. Ultimately, this remodeling produces numerous and specific tailored responses from subcellular reorganization to genetic regulation.

The core molecular mechanisms responsible for the propagation of the intracellular signal, such as protein post-translational modifications, conformational changes, or the formation of macromolecular complexes, are well understood at the molecular scale. However, although signaling is often depicted as linear pathways, how the information transfer induced by signaling events rewires a full network of protein-protein interactions (PPI) supporting a specific cellular response is still imprecise. Understanding this rewiring is essential *(i)* to move from a canonical vision of signaling pathways to the concept of signaling networks, more prone to the molecular investigation of the properties of signaling processes such as decision-making, specificity, redundancy, and robustness, and *(ii)* to decipher the built-in intricacies of the molecular circuitry in the signaling systems.

To investigate this paradigm, we focused on SRC signaling. The first discovered proto-oncogene is highly pleiotropic, as it regulates diverse cellular outputs such as metabolism, proliferation, gene expression, and cell morphology (Parsons and Parsons, 2004). SRC is a non-receptor tyrosine kinase activated by multiple and different receptors. The ability of SRC signaling to induce distinct cellular responses regulating cell biomechanics is key for migration and invasion processes (Boateng and Huttenlocher, 2012). We engineered a photoactivable SRC kinase, optoSRC (OS), that allows differential diffusion of OS inducing two different signaling events in the same epithelial cells, leading to distinct tailored responses, such as the formation of lamellipodia or invadosome (two biomechanical structures) (Kerjouan et al., 2021). These optogenetic manipulations were coupled with time-resolved proteomics of co-purified phosphotyrosine-associated proteins to identify downstream key actors involved in the rewiring of these distinct downstream signaling networks (Kerjouan et al., 2021).

To understand signaling network rewiring downstream of these two SRC-dependent events, we now propose to model the signaling processes by a biased Random Walk with Restart (RWR) in a PPI network. The choice of the RWR algorithm arises naturally when modeling the propagation of a signal as a diffusive process of information (Gleich, 2015; Garrido-Rodriguez et al., 2022). However, although diffusive, the process is not uniform as the usual RWR algorithm implies. Indeed, the diffusion of a sustained signal at equilibrium is computed in the usual RWR as a probability distribution over all the proteins in the network, with the uniformity translated into the equiprobability of interactions of a protein with all its partners. Notably, this does not fit the biological reality: the specificity of some interactions (based on the relative concentration and affinities of involved partners) drives the signal in some regions of the network and not in others, disproving the assumption of equiprobability of the protein interactions, inherent to the regular RWR. The *non-uniformity* of the diffusive process is therefore crucial to fairly model and predict signaling with RWR. Here, we propose to alleviate the equiprobability assumption by introducing a bias in the RWR, i.e., allowing proteins to preferentially interact with some of their partners and compute context-dependent profiles of interactions. Starting from a time-series phosphoproteomic dataset and a Prior Knowledge Network (PKN) corresponding to a PPI network, our OBiWalk (for Optimally Biased Random Walk with Restart) method proposes optimal interaction profiles able to propagate the signal from a controlled kinase source to the differentially phosphorylated substrates identified by phosphoproteomics. This allowed us to propose a contextual reconstruction of signaling scenarios explaining the differential cellular responses of cells subjected to different regimes of optoSRC activation, and to shed new light on how and where decision-making events occur at the network level.

## 2. Methods

We first recall the classical results for Random Walk with Restart (RWR), then describe how we introduce a bias and finally how we compute the optimal bias.

### 2.1. The “standard” Random Walk with Restart

Given a graph *G* = (*P, E*), a probabilistic weighting *w*, a restart distribution *s*, a restart probability *β* ∈ (0, 1] and (*v*_*k*_)_*k*∈ℕ_ a sequence of probability vectors over *P*, then (*v*_*k*_) is a random walk with restart on *G* if:

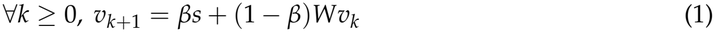

where *W* is the weight matrix associated with *w*. The “standard” RWR corresponds to the choice *W* = *AD*^−1^, with *A* the adjacency matrix of *G* and *D* the diagonal matrix of out degrees of *G*. The limit *v* of a random walk with restart (*v*_*k*_) then satisfies :

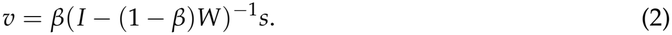

We model signaling as RWR and suppose that we observe the system at equilibrium: we observe *v*.

### 2.2. OBiWalk : The Optimally Biased Random Walk

#### The choice of the weighting

The equiprobability assumption of the “standard” RWR is relaxed by introducing a bias: proteins are allowed to interact preferentially with certain partners, enabling the construction of context-dependent interaction profiles. This approach leverages the optimization of RWR parameters through a linear programming framework, facilitating the learning of interaction profiles for all signaling molecules (in the form of a weighting *w*_opt_ of all edges of the interaction graph). The predicted signal is also computed to best match the observed data at the network’s nodes.

Let us consider an experimental perturbation signaling assay, where *P*_*a*_ is the set of proteins being activated and *P*^*^ the set of proteins differentially phosphorylated, and a measure of phosphorylation *m*^*^(*p*) ∈ ℝ for each protein *p* in *P*^*^.

*G* = (*P, E*), is a network usually built from the merge of a PPI and a Kinase-Substrate network, such that all proteins in *P*^*^ can be reached from *P*_*a*_. Using the same notation as previously :

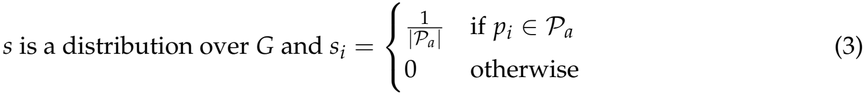

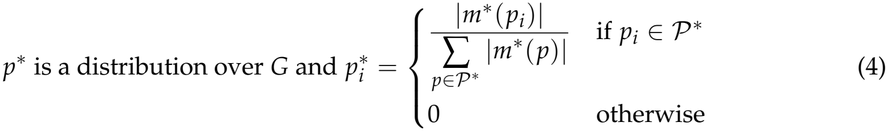

We want to find a positive probabilistic weighting *w*_opt_ such that:

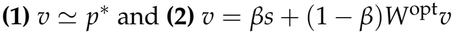

The random walk with restart we are seeking converges to *v*, which is similar to *p*^*^. Defining this similarity depends on the type of experimental data.

Since a protein interacts with available partners, whether or not the cognate interactions are relevant in the signaling process, we choose weightings that conserve a part of uniform diffusion. We model a background interaction noise (*W*_rw_) and seek protein interaction profiles (*W*^opt^) composed of both noise and a context-specific interaction profile (*W*) that we call “bias”:

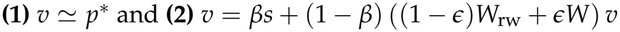

where *ϵ* is the strength of the bias and the optimally biased matrix *W*^opt^ is of the form *W*^opt^ = (1 − *ϵ*)*W*_rw_ + *ϵW*.

#### Using Linear Programming to compute *W*^opt^

Finding such a *W*^opt^, one which produces a *v* which resembles *p*^*^, can be translated into a minimization task. We need to give a mathematical function whose minimum is achieved when **(1)** is satisfied. We will use the following function, we have discussed our choice in (Perrin et al., 2022):

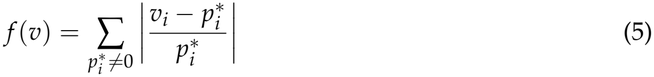

We show in detail, in Supplementary Section 1.1, how this can all be translated into a Linear Program (LP) using a change of variable introduced by Azar et al. (1992), which was also used to optimize the transition probabilities of PageRank (Fercoq et al., 2012). We solve the LP and retrieve *W*^opt^ and *v* which minimize Equation 5. *W*^opt^ is the matrix representing the context-specific interaction profiles of all the proteins in our network that best explain the observed phosphorylation intensities, out of all possible RWR transition matrices.

#### Extraction, from context-specific interaction profiles, of the most contributing paths

We have learned context-specific interaction profiles for all the proteins in our network, yet we expect some proteins to play a more important role in signal propagation than others. We will assess the importance of paths which start at a source protein and end at a target protein, based on the learned interaction profiles *W*^opt^, and report those which contribute most.

For each target protein *p*_*j*_, we can retrieve those paths which explain up to a certain proportion *p*% of the value *v*_*j*_. Indeed, with *v* the limit of the random walk with restart with probabilities *W*^opt^, *v* can be written:

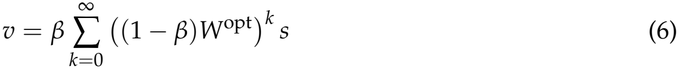

Let us call *w*_1_ the positive weighting associated with *W*_1_ = (1 − *β*)*W*^opt^ then for all *j* such that *p*_*j*_ ∉ *P*_*a*_ (*s*_*j*_ = 0) the following holds, where C(*p*_*i*_, *p*_*j*_) is the set of paths from *p*_*i*_ to *p*_*j*_:

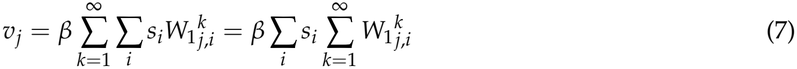

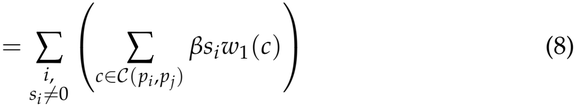

In particular, we decompose *v*_*j*_ when *p*_*j*_ ∈ *P*^*^ is a differentially phosphorylated protein. For each activated protein *p*_*i*_ ∈ *P*_*a*_, each path *c* from *p*_*i*_ to *p*_*j*_ contributes to the value *v*_*j*_ by an amount *βs*_*i*_*w*_1_(*c*). Using this decomposition, we can write a shortest-path algorithm to retrieve paths in order of decreasing contributions (see Supplementary Algorithm 1). We retrieve paths up until the cumulative sum of their contribution is above a predefined threshold *p*% of the value *v*_*j*_, where we usually use the parameter 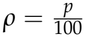 to control the number of retrieved paths.

OBiWalk outputs a series of paths linking source proteins to target proteins, which, taken collectively, can be analyzed as a signaling network. These paths are the most contributing paths as defined by the optimal RWR weighting *W*^opt^.

### 2.3. Paths specific to the signaling process of interest

OBiWalk outputs the most contributing paths: those predicted as playing a key role in the signaling process. To compare similar but different signaling scenarios, we need to discriminate between the ubiquitous and the specific paths, since we will be interested in comparing condition-specific paths. We need a null distribution of the weight of each path, to which we will be able to compare the values from our experiment and decide if they are out-of-distribution. We thus perform an empirical statistical assay where we shuffle the phosphorylation intensities of the proteins using a degree-preserving procedure: we bin the network nodes (proteins) based on degree (number of interactors). We then construct a random phosphoproteomic assay by keeping the same phosphorylation intensities but associating them with randomly drawn substitutes from the same bins. We are then able to call those paths which are weighted significantly higher in our experiment than would be expected from our estimation of the null distribution, from a calculation of empirical p-values. We thus produce 1000 random phosphoproteomic assays, compute the optimal synthetic bias to explain each synthetic dataset, and for each path we count how many times it is weighted higher by any synthetic bias than by the experimental bias. We construct the signaling networks as the union of the paths with low (<0.05) p-values.

### 2.4. Implementation details

We studied the impact of the meta-parameters (restart probability *β*, bias strength *ϵ* and explained fraction *ρ*), and proposed a criterion for choosing their values (see Supplementary Section 1.2). We implemented OBiWalk as a Python package that interfaces with NetworkX (Hagberg et al., 2008), allowing graph building and data preparation to be performed externally in Python. To solve an instance of a biased RWR, we used Pyomo (Bynum et al., 2021; Hart et al., 2011) to formulate the LPs and HiGHS (using an interior-point solver) (Huangfu and Hall, 2018) to solve them (see Figure 1).

**Figure 1.**
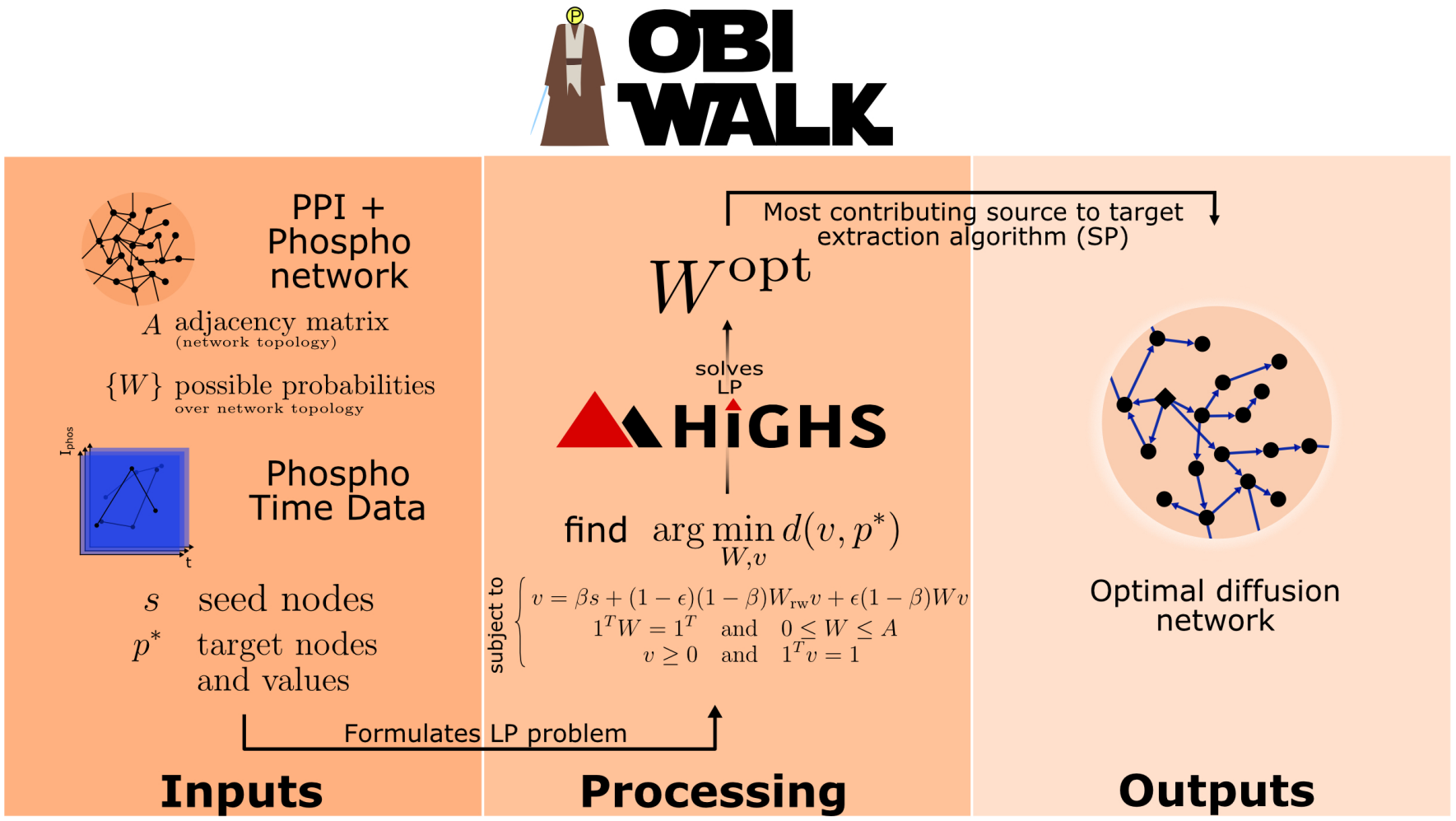
The OBiWalk method finds the most contributing optimal weights to explain quantitative information over a network’s node as a diffusive process (the origin of the diffusion being known). Using a network and quantitative information (here a signaling network and phosphorylation variation), we formulate a Linear Program (LP), the objective function ensuring the solution to be close to the experimental quantitative data. The constraints encapsulate the fact that we are looking for a diffusive process on the network. The LP is fed to HiGHS (Huangfu and Hall, 2018), an academically developed optimizer which finds the optimal diffusive weights *W*^opt^. We extract the most contributing paths using an algorithm that retrieves all shortest paths in decreasing order of contribution.

### 2.5. Datasets

#### A two-condition optoSRC phosphoproteomic assay

The differentially phosphorylated proteins were computed from raw mass spectrometry readings of PY-associated purified proteins (Kerjouan et al., 2021) by first performing a batch correction step (using a mixed linear model) and then performing a limma’s t-test. This procedure yielded 45 differentially phosphorylated proteins across time points in both the OS+CIBN and OS conditions (see Supplementary Section 2.2 for a complete list).

#### The Prior Knowledge Networks: building subcellular PKNs for the optoSRC experiments

We first retrieved all the proteins detected in several proteomic experiments performed on focal adhesions and invadosomes (Winograd-Katz et al., 2014; Horton et al., 2015; Thuault et al., 2020; Zagryazhskaya-Masson et al., 2020; Ezzoukhry et al., 2018; Cervero et al., 2012; Attanasio et al., 2011) since being sites of OS relocalization (Kerjouan et al., 2021). These constitute a common molecular environment background shared between the two PKNs, OS+CIBN and OS. Proteins experimentally detected as differentially phosphorylated in each condition (Kerjouan et al., 2021) are then added to produce two initial sets of proteins *I*_*OS*_ and *I*_*OS*+*CIBN*_.

In each condition *X* we first build a phosphorylation-only network by retrieving all Kinase-Substrate (KS) interactions from SignorDB (Lo Surdo et al., 2023) when both kinase and substrate are in *I*_*X*_, we then extract the largest connected component from this directed network. In both conditions, this yielded networks with 142 nodes (proteins) and 242 edges (KS interactions). We then added all interactions taken from an in-house built PPI network (Ribeiro et al., 2019), where both interactors were in *I*_*X*_ and at least one was in the previously built phosphorylation-only directed network, thereby building a network of 654 proteins and 4926 edges (KS + direct interaction) for the OS+CIBN condition and of 658 proteins and 4936 edges for the OS condition. In order to show that the networks were extremely similar, and thus that they were not *a priori* tailored to produce different results in the two conditions, we computed the Jaccard Index 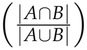 for both the sets of nodes 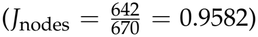 and the sets of edges 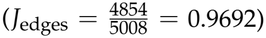 of the two networks.

#### The HPN-DREAM dataset

We used a part of the HPN-DREAM dataset (Hill et al., 2016) as a benchmark to compare OBiWalk and PHONEMeS. The HPN-DREAM dataset corresponds to the results of an extensive RPPA (reverse-phase protein array) experiment using antibodies against numerous specific phosphosites. We use 16 “biological contexts” (cell-line × stimulus) from the experiment. In each biological context, the phosphorylation status of 53 phosphosites has been monitored. The computation from RPPA data of the perturbed phosphosites upon activation was performed in (Hill et al., 2017). The datasets of perturbed phosphosites upon inhibition are available on the associated GitHub. For each of the biological contexts without inhibition, we performed a limma’s t-test between pre-stimulation and post-stimulation measurements to retrieve differentially phosphorylated phosphosites.

#### Running PHONEMeS and OBiWalk on PHONEMeS’ PKNs

We ran PHONEMeS in R using PHONEMeS’ GitHub as a reference. For all biological contexts, the method produced a context-specific network, and we retrieved the underlying PKN it built through OmniPath and some processing steps. These general signaling networks were then used as the KS networks in OBiWalk, in place of SignorDB. These directed networks have ∼1660 proteins (and few phosphosites) and ∼10000 edges. For each biological context, we built our PKN using the corresponding PHONEMeS PKN as Kinase-Substrate network. We mapped the phosphosites onto proteins unless they were differentially phosphorylated. If they were, we kept the phosphosites and added edges towards all the protein’s interactors. Because our method relies on both KS interactions and protein-binding information, we included proteins that have a direct binary interaction taken from our in-house built PPI network (Ribeiro et al., 2019) with any protein in the KS network. The resulting networks consisted of ∼8400 proteins and ∼54000 interactions.

## 3. Results

### 3.1. OBiWalk analysis of the different optoSRC-dependent phosphoproteomic experiments

In previous work (Kerjouan et al., 2021), we produced an opto-genetically engineered mutant of the c-SRC kinase named optoSRC (OS), using the CRY2 optogenetic probe. Upon optoSRC photoactivation (OS condition alone), light-sensitive nanoclusters of OS diffuse rapidly through 3D motility, localize in focal adhesion sites, and 20 min of this continuous activation induces the formation of invadosome structures, i.e. intracellular actin-rich rings capable of degrading the extracellular matrix. Conversely, in the presence of the protein CIBN anchored at the plasma membrane (OS+CIBN condition), light-sensitive nanoclusters of OS diffuse slowly through 2D motility and also localize to focal adhesion sites. 5 min of activation of OS+CIBN cells induces only focal adhesions and lamellipodia, while invadosomes are not detected. By this method, it was possible to induce two distinct cellular responses (OS=invadosome and OS+CIBN=focal adhesions-lamellipodia) in the same cells and under the same light activation regime, due to two different decision-making events. The associated distinct downstream signaling circuits were further characterized by time-resolved phosphoproteomic assays (Kerjouan et al., 2021). From these experiments, we retrieved four differential phosphorylation profiles: one for the 5-0 min interval and another for the 20-0 min interval, in both OS and OS+CIBN conditions. We analyze these phosphoproteomics datasets using OBiWalk.

### 3.2. Predicting signaling networks: running OBiWalk on the optoSRC phosphodataset

The OBiWalk algorithm has been run on the four phosphorylation profiles obtained in both conditions of OS activation (T5min-T0/OS, T20min-T0/OS, T5min-T0/OS+CIBN, T20min-T0/OS+CIBN) using the appropriate PKNs (see section 2.5). For each condition, OBiWalk extracts a set of paths connecting an activated signaling element to its associated phosphorylated elements (see Figure 2 and Supplementary Section 2.4). We then analyze OBiWalk’s output signaling networks by characterizing, at each time, the common and specific subnetworks for each condition.

**Figure 2.**
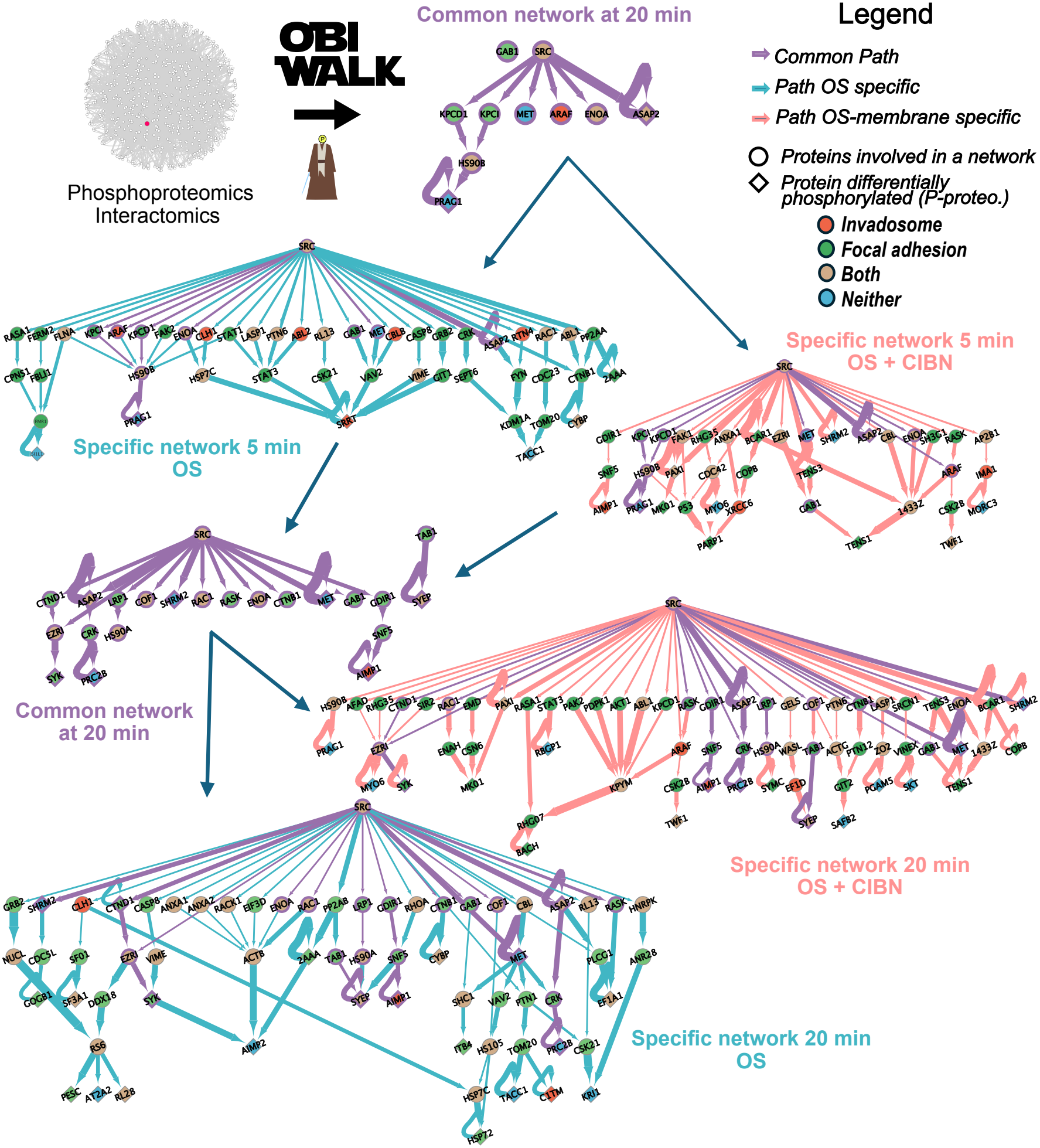
Application of OBiWalk on a phosphoproteomic dataset downstream of optogenetic activations (5 or 20 min) of either OS or OS+CIBN, leading respectively to invadosome or focal adhesion/lamellipodia formations (Kerjouan et al., 2021). OBiWalk allows deciphering paths linking the optoSRC source to the phosphorylated proteins (diamond) through specific proteins involved in the PPI (circle). Proteins associated with invadosome (red), focal adhesions (green), both (brown), none (blue). Purple paths: common central network shared by both activation regimes at 5 or 20 min. Turquoise and pink paths: specific paths formed downstream of the activation of OS and OS+CIBN, respectively.

The “T5min-T0/OS+CIBN” network is constructed by first running OBiWalk on the “T5min-T0/OS+CIBN” phosphorylation profile, which extracts 123 paths from optoSRC to differentially phosphorylated proteins. Secondly, out of those 123, 31 are kept after the empirical statistical test. Finally, the union of those 31 paths forms the “T5min-T0/OS+CIBN” network. The same procedure is used to build the networks corresponding to the three other conditions. The “T20min-T0/OS+CIBN” network is the union of 60 paths, the “T5min-T0/OS” network is the union of 36 paths, and the “T20min-T0/OS” network is the union of 55 paths.

In the “T5min-T0/OS+CIBN” network, the 31 paths are composed of 38 different proteins (out of 654 proteins in the PKN): 16 of which are MS detected in focal adhesions only, 4 are MS detected in invadosomes only, 13 are detected in both, and 5 were not detected in the MS experiments we used but are differentially phosphorylated downstream of optoSRC. In the “T5min-T0/OS” network, the 36 paths are composed of 48 different proteins (out of 658 proteins in the PKN): 25 of which are MS-detected in focal adhesions only, 6 are MS-detected in invadosomes only, 13 are detected in both, and 4 were not detected in the MS experiments we used but are differentially phosphorylated downstream of optoSRC. These two networks, as well as their intersection, are represented in the top part of Figure 2.

The “T20min-T0/OS+CIBN” and the “T20min-T0/OS” networks are represented graphically both as networks (bottom part of Figure 2) and as Venn diagrams (in the **top** part of Figure 3) that show the distribution of the proteins in their respective PKNs.

**Figure 3.**
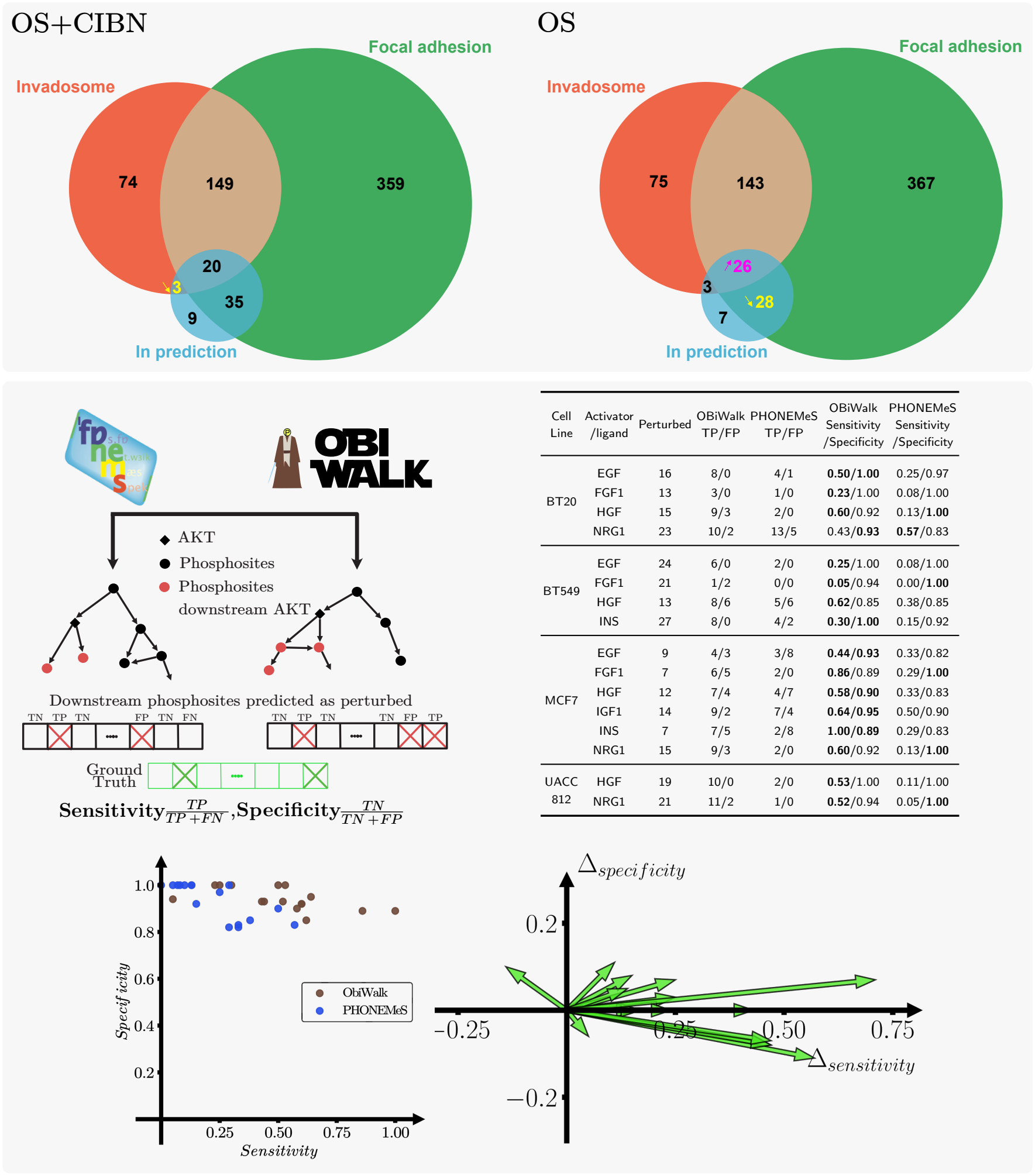
**top** Proteins of T20min-T0 predicted networks in both conditions (blue circle), out of invadosome and focal adhesion proteins from the respective PKNs (red and green circles). Results of single-sided binomial tests (*α* = 0.05) are shown: depletions in yellow, enrichment in magenta. **bottom** Method and results of PHONEMeS and OBiWalk comparison using the HPN-DREAM dataset. Both methods take as input the differentially phosphorylated phosphosites before and after stimulation. The network outputs of both methods are treated in the same way: the phosphosites predicted as being downstream of AKT are predicted as being perturbed upon inhibition of AKT. These predictions are compared to ground-truth experimental measures of AKT inhibition perturbations to compute both specificity and sensitivity scores. This procedure is repeated for all 16 biological contexts (cell-line / stimulation). **table** : The sensitivity and specificity of the prediction of both methods for the AKT inhibitor prediction. Bold indicates when a method’s sensitivity and/or specificity is strictly larger than the other’s. Mean sensitivity/specificity for OBiWalk: 0.51/0.94. Mean sensitivity/specificity for PHONEMeS : 0.23/0.93. **left-hand plot**: Distribution of the biological contexts on the sensitivity/specificity plane for each method. We observe a general shift to the right as OBiWalk results are generally more sensitive. This trend is also described in the **right-hand plot**, where for each biological context, we compute the difference between OBiWalk and PHONEMeS results, accounting for the paired (context-wise) predictions. The wealth of genetic and biochemical data suggests two major revisions to the traditional, canonical view of signaling pathways: (1) a massive increase in the number of components linked to a particular pathway and (2) an appreciation for the variable quantitative contribution of each of these new components to dynamic signal propagation

In order to assess the biological relevance of the OBiWalk predicted condition-specific networks on the optoSRC phosphoproteomic data set, we tested (using a single-sided binomial test) for enrichment of focal adhesion-only proteins, depletion of invadosome-only proteins and enrichment of proteins detected in both subcellular structures in the OS+CIBN condition at T20. Conversely, in the OS condition at T20, we tested for enrichment of invadosome-only proteins, depletion of focal adhesion-only proteins and enrichment of proteins detected in both subcellular structures. These different enrichment/depletion tests are summarized in the Venn diagrams at the **top** of Figure 3. That is, we tested for enrichment for the expected subcellular structure as well as depletion of the antagonist structure in each condition.

In both cases, there is no significant enrichment of proteins involved in the expected phenotypes. However, invadosome-associated proteins are significantly depleted in the OS+CIBN condition, promoting a focal adhesion-based response, and focal adhesion-associated proteins are similarly depleted in the OS condition, promoting invadosome formation. With SRC as the same signaling element, these observations suggest first that two different decision-making events emerge from the same molecular environment (in terms of proteins considered). There is not a specific signaling route for either one or the other cellular response but rather a reorganization of a signaling network. Secondly, this means that the emergence of a specific cellular response is rather due to a decrease/lack of recruitment of the proteins involved in the alternative phenotype. Starting from a common ensemble of interactomic possibilities, decision-making might therefore arise through the signal being diverted away from effectors rather than by being driven towards some others.

### 3.3. Analyzing predicted optoSRC-mediated signaling networks

To provide a molecular explanation for the specificity of SRC signaling in eliciting distinct cellular responses, we applied OBiWalk to phosphoproteomics data produced by distinct optoSRC activation regimes (Kerjouan et al., 2021). We used interactomics data from representative components of invadosomes, focal adhesions or lamellipodia, or both (Figure 2, red, green and brown nodes, respectively), as these were the induced adhesion structures. OBiWalk was thus used to predict protein paths originating from the controlled signaling source of optoSRC and directed towards its phospho-substrates, as identified by differential phosphoproteomics (diamond nodes; (Kerjouan et al., 2021)). Activated OS induces invadosome formation after 20 min of stimulation, whereas membrane-tethered OS (OS+CIBN) induces lamellipodia after 5 min of activation (Kerjouan et al., 2021). We therefore analyzed the paths/networks generated by OBiWalk at these two time points (5 versus 20 min).

Path analysis revealed, first, that a subset of paths is conserved across all activation conditions, i.e. different activation regimes with different durations, whereas other paths are specific to each of the optoSRC activation regimes. The SRC-MET (a receptor tyrosine kinase), SRC-ENOA (an RNA-binding protein with a high specificity for SRC kinase), SRC-ASAP2 (ARF1 signaling), SRC-GAB1 (adaptor protein) and SRC-HSP90B (a chaperone regulating multi-protein assembly) links were highly shared, since used in all activation conditions. Second, some paths were shared between both conditions but only after 5 min of activation, such as SRC-ARAF (a Ser/Thr kinase of the RAF pathway) and SRC-PRAG (a pseudo-kinase involved in SRC signaling regulation), whereas others were shared only at 20 min, including SRC-SHRM2, SRC-CFL1, SRC-RAC1, SRC-CTNNB1, SRC-CTNND1-EZR-SYK, SRC-KRAS, SRC-GDIR… -AIMP.

Since invadosome induction occurs mainly after 15-20 min (Kerjouan et al., 2021), the ability of OBiWalk to describe the molecular basis of specific decision-making was challenged by analyzing the evolution of signaling paths between short and long stimulations in the different OS activation regimes. The differences in SRC decision-making should thus be revealed by both comparing 5 and 20 min under OS activation and the OS and OS+CIBN paths at 20 min. Shared nodes were present in all components of the signaling network, confirming that not a single specific path explains invadosome formation; rather, the OS-associated decision-making events emerge from the interface between shared and specific paths in this condition (OS, 20 min) and a subtle reorganization of the signaling network. Interestingly, these paths converged towards numerous components associated with ribosome biology (RS6, AIMP2), consistent with known interactors of a main driver of invadosome, the adaptor TKS5, involved in the regulation of protein synthesis and ribosomal functions (Thuault et al., 2020; Normand et al., 2025).

Sustained lamellipodia formation is supported by the analysis of the paths generated in the OS+CIBN activation mode. First, although both kinases FAK1 (FAK) and Pyk2 (FAK2) are present in the initial conditions, OBiWalk predicts specifically the association with FAK1 (FAK) downstream of OS+CIBN at 5 min, when lamellipodia appear: these two homologous kinases differ in that FAK1 is predominantly functionally associated with focal adhesion/lamellipodia biology, whereas Pyk2 is more important for invadosome regulation (Swaminathan et al., 2016; Genna et al., 2018). At the time of lamellipodia decision-making events (5 min) downstream of OS+CIBN activation, convergence elements (i.e., nodes where distinct signaling routes originating from optoSRC meet, therefore representing robust candidates for key signaling hubs), separate into three specific complexes. The link between lamellipodia and the GDIR-SNF5-AIMP1 complex is less documented than the links to the two complexes formed by CDC42-FAK1-PXN-ARHGAP35 (a Rho GAP)-ANXA1-BCAR1 and EZR-MET-ASAP2-ENOA-BCAR1-ARAF-CBL-14-3-3*ζ*-TNS3 & TNS1. Some complexes also appear stable over time (present at 5 and 20 min), reinforcing their signaling relevance for lamellipodia biology; this is the case for the ENOA-14-3-3*ζ* and the GAB1-MET-TNS3-TNS1 complexes. These results highlight the importance of the adaptor 14-3-3*ζ*. This association between 14-3-3*ζ* and optoSRC-dependent lamellipodia formation predicted by OBiWalk aligns with its reported role in ECM remodeling (Kular et al., 2015) and its negative regulation of pro-contractile ROCK signaling (an antagonistic pathway to lamellipodia formation).

In addition to suggesting novel invadosome functions or regulatory mechanisms by connecting new potential functions (such as folate metabolism via MTHFD1) with well-established invadosome components, OBiWalk also proposes novel paths with biological relevance. To illustrate this, we focus on two observations proposed by OBiWalk without *a priori* knowledge. Although having a central and shared role in lamellipodia (Woodside et al., 2001; Singh, 2016) and invadosome formation (Ghasempour et al., 2024), the signaling element SYK presents the specificity to be activated in a molecular environment rich in phosphotyrosines, induced by the previous activities of other kinases, appearing as a second layer of amplification of phospho-signaling. Interestingly, OBiWalk was able to retrieve this characteristic, as SYK appears in paths only after long-lasting optogenetic activation (20 min in OS and OS+CIBN conditions). These temporal effects revealed by OBiWalk are also in line with the complexification and increase in common paths observed as the stimulation duration increases (5-20 min, purple paths). For example, the SRC-ASAP2 path at 5 min becomes the SRC-ASAP2-CRK-PRTC2B path at 20 min, supporting the integration of SRC and ARF signaling through the adaptor CRK and the RNA-binding protein PRTC2B.

Secondly, OBiWalk proposes that OS activation is associated with both STAT1 and STAT3, whereas OS+CIBN activation was only associated with STAT3 (at 20 min). STAT1 appears frequently associated with an antagonistic activity to STAT3. To test this prediction of OBiWalk, 15 STAT3-dependent genes that were expressed in MDCKs were picked, and the variation of their expression was monitored by qPCR downstream of the two different regimes of activation. As suggested by OBiWalk, OS+CIBN activation was rather associated with an increase in the expression of STAT3-dependent genes, while OS activation was promoting a decrease in their expression. This experimental validation supports this prediction of OBiWalk concerning the preferential association of STAT3 with OS+CIBN activation regime (see Supplementary Figure 4).

OBiWalk results appear coherent with numerous previous data. They identify and discriminate between common and specific signaling elements and propose new molecular hypotheses that will guide future experimental approaches.

### 3.4. Comparison to PHONEMeS using the HPN-DREAM dataset

To compare OBiWalk to a recent and standard method of phosphoproteomic analysis, the PHONEMeS method (Gjerga et al., 2021), we assessed both methods’ efficiency in predicting the effects of the AKT inhibitor GSK690693 in 16 biological contexts. PHONEMeS builds a context-specific PKN and identifies an optimal subnetwork representing the flow of information from a source node to target nodes, using phosphoproteomic data, and can therefore readily be applied in the same contexts as OBiWalk.

In Figure 3, we evaluate OBiWalk and PHONEMeS predictions on the effect of the AKT inhibitor. For each of these 16 biological contexts, both methods produced networks that connected the ligand to some of the 53 phosphosites, and we retrieved those predicted downstream of the different AKT proteins. In each biological context, we computed the sensitivity (TP/(TP+FN)) and the specificity (TN/(TN+FP)) of both methods. In 93.75% of the tested cases, OBiWalk outperforms PHONEMeS for sensitivity and in 58.33% for specificity, if we remove ties. Therefore, compared to PHONEMeS, OBiWalk correctly predicts more perturbed phosphosites as being downstream of the AKTs while including, on average, fewer non-perturbed phosphosites.

## 4. Discussion

### 4.1. OBiWalk at a glance

OBiWalk reformulates the classical Random Walk with Restart by relaxing the hypothesis of equiprobability of the interaction of a protein with its partners. Using Linear Programming as a framework to optimize these biased random walks, the method learns, from phosphoproteomic data, an optimal weighting of the edges of the interaction network which best reproduces the observed phosphorylation intensities on the differentially phosphorylated nodes. Applied to two activation regimes of optoSRC, the method reconstructs condition-specific signaling networks, organized around a common subnetwork of shared paths entangled into subnetworks of paths specific to each induced cellular response (lamellipodia vs invadosomes). These networks led to the formulation and experimental validation (via qPCR) of a prediction about the differential activation of transcription factors.

### 4.2. Advantages of OBiWalk

Unlike network reconstruction methods based on the optimization of a subnetwork (discrete 0-1 weighting of the edges) linking a source to targets as PHONEMeS does, OBiWalk maintains *a priori* the entire interaction network and weighs every edge continuously, allowing us to consider both highly contributing interactions as well as those with smaller contributions through participating in the robustness and redundancy of the signaling apparatus. Our formulation as a Linear Program, derived from the work of (Azar et al., 1992), offers a clear mathematical framework to learn interaction profiles specific to a given biological context, while remaining explainable in terms of paths and their individual contribution to the observed values on each node. The results on the HPN-DREAM dataset clearly illustrate this advantage: OBiWalk outperforms PHONEMeS in terms of sensitivity in 93.75% of the tested cases, suggesting that taking into account the weighted contributions of each edge, rather than only their presence or absence, captures more truly perturbed phosphosites without compromising on specificity. Moving from equiprobable interactions to variable interaction probability is in line with new advances in quantitative interactomics aiming at defining functional biochemical complexes and the elements explaining their dynamic interactions (Zambo et al., 2022). Our approach, and its comparative results, support the claim made in (Friedman and Perrimon, 2007):

OBiWalk takes into account all the interactors of the signaling proteins through its large PKN, and therefore reflects that they could all play a role in signal propagation. Indeed, when observing the signaling networks produced by our method on the optoSRC dataset (Figure 2), it noticeably proposes multiple new functional associations of proteins which were up to now not characterized as having a role in SRC signaling, while preserving those whose roles were already known, probably because of their more central role in the signaling downstream of optoSRC.

### 4.3. Potential applications beyond phosphoproteomics

Although developed and validated on phosphoproteomic data, OBiWalk’s formulation and optimal weighting computation are generic: it only requires a set of activated sources, a set of targets with an associated intensity and a network linking the two. This generic nature allows application to other types of differential quantitative omics data, such as transcriptomic readouts. The method can indeed be transposed to other signaling pathways and gene regulatory networks.

### 4.4. Interests for biologists

In OBiWalk signaling networks, functionally relevant convergence elements appear e.g., activation of SYK in both activation regimes, a specific link of 14-3-3 and lamellipodia biology or conserved paths including the RBP ENOA. The importance of this convergence is reinforced by our STAT analysis since STAT3 activation appears more associated with OS+CIBN condition. Indeed, OS+CIBN is able to induce epithelial-mesenchymal transition (EMT, (Moitrier et al., 2019)), a biological process that has been largely promoted by STAT3 (Wendt et al., 2014), in contrast to its antagonist element STAT1 associated with OS only. Thus, the proposed and unknown paths could be important new directions of research in the field of invadosome or EMT.

### 4.5. Limits of OBiWalk

The quality of the PKN strongly conditions the results: its construction relies on interaction databases (SignorDB, PPI databases) whose coverage and annotation biases might orient the method’s path discovery towards extensively studied proteins and pathways. These biases will definitely impact the most contributing path extraction procedure, but they should be mitigated by the empirical statistical test, which should filter out those paths whose weight is only strong due to coverage and annotation biases. One cannot guard against the incompleteness of interaction data; we therefore argue in favor of being as inclusive as possible when constructing the PKNs. In any case, we expect to substantially reduce the number of hypotheses for the explanation of a particular signaling scenario by using OBiWalk (see OBiWalk’s sensitivity in **bottom** of Figure 3). We hope that further application of our method using experimental data from a variety of contexts will guide biologists in formulating hypotheses about the signaling system they study.

## Data availability

The data underlying this article are available on Zenodo at https://doi.org/10.5281/zenodo.14228715, which also contains Docker images with all dependencies installed. The code is available on GitHub at https://github.com/TAGC-NetworkBiology/OBiWalk.

## Author contributions statement

J.P. and C.B. conceived the method, J.P. implemented the algorithm and conducted all computations, O.D. and C.O. performed experimental validation, O.D. and C.B. initiated, managed and funded the project. J.P., O.D. and C.B. wrote and reviewed the manuscript.

## Acknowledgments

J.P. is a doctoral fellow of the French Ministry of Higher Education and Research. This work is supported by funds from the Agence Nationale de la Recherche to O.D (ANR-22-CE13-0046-03: NODES). The Institut Français de Bioinformatique (ANR-11-INBS-0013) and the Centre de Calcul Intensif d’Aix-Marseille are acknowledged for granting access to their high-performance computing resources.

## References

F. Attanasio, G. Caldieri, G. Giacchetti, R. van Horssen, B. Wieringa, and R. Buccione. Novel invadopodia components revealed by differential proteomic analysis. European journal of cell biology, 90(2-3):115–127, 2011.

Y. Azar, A. Z. Broder, A. R. Karlin, N. Linial, and S. Phillips. Biased random walks. pages 1–9, 1992.

L. R. Boateng and A. Huttenlocher. Spatiotemporal regulation of src and its substrates at invadosomes. European journal of cell biology, 91(11-12):878–888, 2012.

M. L. Bynum, G. A. Hackebeil, W. E. Hart, C. D. Laird, B. L. Nicholson, J. D. Siirola, J.-P. Watson, and D. L. Woodruff. Pyomo–optimization modeling in python, volume 67. Springer Science & Business Media, third edition, 2021.

P. Cervero, M. Himmel, M. Krüger, and S. Linder. Proteomic analysis of podosome fractions from macrophages reveals similarities to spreading initiation centres. European journal of cell biology, 91(11-12): 908–922, 2012.

Z. Ezzoukhry, E. Henriet, F. P. Cordelières, J.-W. Dupuy, M. Maître, N. Gay, S. Di-Tommaso, L. Mercier, J. G. Goetz, M. Peter, et al. Combining laser capture microdissection and proteomics reveals an active translation machinery controlling invadosome formation. Nature communications, 9(1):2031, 2018.

O. Fercoq, M. Akian, M. Bouhtou, and S. Gaubert. Ergodic control and polyhedral approaches to pagerank optimization. IEEE Transactions on Automatic Control, 58(1):134–148, 2012.

A. Friedman and N. Perrimon. Genetic screening for signal transduction in the era of network biology. Cell, 128(2):225–231, 2007.

M. Garrido-Rodriguez, K. Zirngibl, O. Ivanova, S. Lobentanzer, and J. Saez-Rodriguez. Integrating knowledge and omics to decipher mechanisms via large-scale models of signaling networks. Molecular systems biology, 18(7):e11036, 2022.

A. Genna, S. Lapetina, N. Lukic, S. Twafra, T. Meirson, V. P. Sharma, J. S. Condeelis, and H. Gil-Henn. Pyk2 and fak differentially regulate invadopodia formation and function in breast cancer cells. Journal of Cell Biology, 217(1):375–395, 2018.

S. Ghasempour, A. M. Muise, and S. A. Freeman. Podosome nucleation is facilitated by multivalent interactions between syk and itam-containing membrane complexes. The Journal of Immunology, 213(7): 988–997, 2024.

E. Gjerga, A. Dugourd, L. Tobalina, A. Sousa, and J. Saez-Rodriguez. Phonemes: efficient modeling of signaling networks derived from large-scale mass spectrometry data. Journal of Proteome Research, 20(4): 2138–2144, 2021.

D. F. Gleich. Pagerank beyond the web. siam REVIEW, 57(3):321–363, 2015.

A. A. Hagberg, D. A. Schult, and P. J. Swart. Exploring network structure, dynamics, and function using networkx. In G. Varoquaux, T. Vaught, and J. Millman, editors, Proceedings of the 7th Python in Science Conference, pages 11–15, Pasadena, CA USA, 2008.

W. E. Hart, J.-P. Watson, and D. L. Woodruff. Pyomo: modeling and solving mathematical programs in python. Mathematical Programming Computation, 3(3):219–260, 2011.

S. M. Hill, L. M. Heiser, T. Cokelaer, M. Unger, N. K. Nesser, D. E. Carlin, Y. Zhang, A. Sokolov, E. O. Paull, C. K. Wong, et al. Inferring causal molecular networks: empirical assessment through a community-based effort. Nature methods, 13(4):310–318, 2016.

S. M. Hill, N. K. Nesser, K. Johnson-Camacho, M. Jeffress, A. Johnson, C. Boniface, S. E. Spencer, Y. Lu, L. M. Heiser, Y. Lawrence, et al. Context specificity in causal signaling networks revealed by phosphoprotein profiling. Cell systems, 4(1):73–83, 2017.

E. R. Horton, A. Byron, J. A. Askari, D. H. Ng, A. Millon-Frémillon, J. Robertson, E. J. Koper, N. R. Paul, S. Warwood, D. Knight, et al. Definition of a consensus integrin adhesome and its dynamics during adhesion complex assembly and disassembly. Nature cell biology, 17(12):1577–1587, 2015.

Q. Huangfu and J. J. Hall. Parallelizing the dual revised simplex method. Mathematical programming computation, 10(1):119–142, 2018.

A. Kerjouan, C. Boyault, C. Oddou, E. Hiriart-Bryant, A. Grichine, A. Kraut, M. Pezet, M. Balland, E. Faurobert, I. Bonnet, et al. Control of src molecular dynamics encodes distinct cytoskeletal responses by specifying signaling pathway usage. Journal of cell science, 134(2):jcs254599, 2021.

J. Kular, K. G. Scheer, N. T. Pyne, A. H. Allam, A. N. Pollard, A. Magenau, R. L. Wright, N. Kolesnikoff, P. A. Moretti, L. Wullkopf, et al. A negative regulatory mechanism involving 14-3-3ζ limits signaling downstream of rock to regulate tissue stiffness in epidermal homeostasis. Developmental cell, 35(6):759–774, 2015.

P. Lo Surdo, M. Iannuccelli, S. Contino, L. Castagnoli, L. Licata, G. Cesareni, and L. Perfetto. Signor 3.0, the signaling network open resource 3.0: 2022 update. Nucleic acids research, 51(D1):D631–D637, 2023.

S. Moitrier, N. Pricoupenko, A. Kerjouan, C. Oddou, O. Destaing, A. Battistella, P. Silberzan, and I. Bonnet. Local light-activation of the src oncoprotein in an epithelial monolayer promotes collective extrusion. Communications Physics, 2(1):98, 2019.

L. Normand, B. Bonnard, M. Sala, S. Di Tommaso, C. Dourthe, A.-A. Raymond, J.-W. Dupuy, L. Mercier, J. G. Goetz, V. Moreau, et al. Tks5 interactome reveals endoplasmic-reticulum-associated translation machinery in invadosomes. The FEBS Journal, 292(23):6400–6419, 2025.

S. J. Parsons and J. T. Parsons. Src family kinases, key regulators of signal transduction. Oncogene, 23(48): 7906–7909, 2004.

J. Perrin, O. Destaing, and C. Brun. Discovery of potential functional paths by integration of phosphoproteomics data in the ppi network using a rwr framework. JOBIM 2022, July 05-08 - Proceedings, pages 139–145, 2022.

D. M. Ribeiro, G. Briere, B. Bely, L. Spinelli, and C. Brun. Moondb 2.0: an updated database of extreme multifunctional and moonlighting proteins. Nucleic Acids Research, 47(D1):D398–D402, 2019.

R. Singh. Central role of pi 3k–syk interaction in fibrinogen-induced lamellipodia and filopodia formation in platelets. FEBS Open Bio, 6(12):1285–1296, 2016.

V. Swaminathan, R. Fischer, and C. M. Waterman. The fak–arp2/3 interaction promotes leading edge advance and haptosensing by coupling nascent adhesions to lamellipodia actin. Molecular biology of the cell, 27(7):1085–1100, 2016.

S. Thuault, C. Mamelonet, J. Salameh, K. Ostacolo, B. Chanez, D. Salaün, E. Baudelet, S. Audebert, L. Camoin, and A. Badache. A proximity-labeling proteomic approach to investigate invadopodia molecular landscape in breast cancer cells. Scientific Reports, 10(1):6787, 2020.

M. K. Wendt, N. Balanis, C. R. Carlin, and W. P. Schiemann. Stat3 and epithelial–mesenchymal transitions in carcinomas. Jak-stat, 3(2):e28975, 2014.

S. E. Winograd-Katz, R. Fässler, B. Geiger, and K. R. Legate. The integrin adhesome: from genes and proteins to human disease. Nature reviews Molecular cell biology, 15(4):273–288, 2014.

D. G. Woodside, A. Obergfell, L. Leng, J. L. Wilsbacher, C. K. Miranti, J. S. Brugge, S. J. Shattil, and M. H. Ginsberg. Activation of syk protein tyrosine kinase through interaction with integrin β cytoplasmic domains. Current Biology, 11(22):1799–1804, 2001.

Zagryazhskaya-Masson, P. Monteiro, A.-S. Macé, A. Castagnino, R. Ferrari, E. Infante, A. Duperray-Susini, F. Dingli, A. Lanyi, D. Loew, et al. Intersection of tks5 and fgd1/cdc42 signaling cascades directs the formation of invadopodia. Journal of Cell Biology, 219(9):e201910132, 2020.

Zambo, B. Morlet, L. Negroni, G. Trave, and G. Gogl. Native holdup (nhu) to measure binding affinities from cell extracts. Science Advances, 8(51):eade3828, 2022.

