## Supplementary files for "OBiWalk: Learning specific signaling interaction networks from a diffusion-based model using phosphoproteomic data"

### OBiWalk: Supplementary Material


#### 1 Supplementary Methods

##### 1.1 The optimally biased Random Walk with restart as a LP

###### Linear Programs

A Linear Program is a problem which can be formulated as follows:

Find a vector $x \in \mathbb{R}^N$, its components are the variables, such that a linear objective function $c^T x$ is optimized (maximized or minimized), under linear constraints of the form $A_i x \leq b$ or $A_j x = d$.

###### The optimally biased Random Walk with restart as a LP

In our formulation, both $v$ and $W$ will be variables to optimize.

**(1)** The linear objective function represents $v$'s adequacy to $p^*$: We will want to minimize

$$\sum_{p_i^* \neq 0} |v_i - p_i^*| \tag{1}$$

This function is minimal when the random walk with restart values on the differentially phosphorylated proteins match exactly the observed phosphorylation.

The objective function in Equation 1 suffers, in our opinion, from the difference in scale between the phosphorylation intensities. The cost of $v_i = (1 - \delta)p_i^*$ is $\delta p_i^*$ therefore the objective function will better fit $v_i$ for those proteins $p_i$ with high phosphorylation intensities than those with low intensities. A way around this problem is to consider fitting the fold-change :

$$\sum_{p_i^* \neq 0} \left| \frac{v_i - p_i^*}{p_i^*} \right| \tag{2}$$

The absolute values can be linearized by adding variables and constraints to the optimization problem.

<u>**(2)** Describing the space of admissible values for $v$ and $W$ as a set of linear constraints :</u>

- $v$ is a distribution:

$$v \geq \mathbf{0} \text{ and } \mathbb{1}^T v = 1 \tag{3}$$

- $W$ is associated with a probabilistic weighting of $G$:

$$\mathbb{1}^T W = \mathbb{1}^T \text{ and } 0 \leq W \leq A \tag{4}$$

  where 0 here is the all-zero matrix and A is the adjacency matrix

- $v$ is the limit of the RWR with weight matrix W :

$$v = \beta s + (1 - \epsilon)(1 - \beta)W_{\text{rw}}v + \epsilon(1 - \beta)Wv \tag{5}$$

But Equation 5 is not linear in $W$ and $v$ because of the product $Wv$, using a trick found in **?** we introduce the change in variable $B = W \times \text{diag}(v)$ where $\text{diag}(v)$ is the diagonal matrix whose diagonal entries are the $v_i$ and (Equation 4 & Equation 5) become:

$$\mathbb{1}^T B = v^T \text{ and } 0 \leq B \leq A \times \text{diag}(v) \tag{6}$$

$$v = \beta s + (1 - \epsilon)(1 - \beta)W_{\text{rw}}v + \epsilon(1 - \beta)B\mathbb{1} \tag{7}$$

Using an objective function and these linear constraints, we can find an optimal value for $v$ and $B$, such that $v$ represents the signaling event of interest. We can retrieve $W^{\text{opt}}$ since:

$$W^{\text{opt}} = (1 - \epsilon)W_{\text{rw}} + \epsilon B \times (\text{diag}(v))^{-1}$$

#### 1.2 OBiWalk's parameters : $\beta$, $\rho$ and $\epsilon$

There are three meta-parameters in the method: the restart probability $\beta$, the contribution fraction $\rho$ and the bias strength $\epsilon$. We will discuss the choice of their value: we show that we can hope to estimate $\beta$ from the intensity data, that the bias strength can be chosen using a minimum criterion and that $\rho$ controls the pathwayness (pathway-likeness) of the produced signaling networks.

##### 1.2.1 Inferring the restart probability $\beta$ from data

The restart probability can be approximated from data: indeed let's suppose the post-activation phosphorylation landscape can be represented as a distribution $p^*$, then the limit of the random walk process should be equivalent to $p^*$:

$$p^* \simeq v = \beta s + \beta(1-\beta) \sum_{k=1}^{\infty} (1-\beta)^{k-1} W^k s$$

therefore if $\beta$ is close to 1 then $p^* \simeq \beta s$. Since $p^*$ and $s$ are conditioned by the experimental assay one can hope in some cases to infer a realistic $\beta$. $\beta$ is therefore considered as the normalized phosphorylation intensity of activated proteins among the differentially phosphorylated proteins. When running OBiWalk on the optoSRC phosphorylation datasets, we used an arbitrary value for $\beta = 0.7$.

##### 1.2.2 The parameters $\beta$ and $\rho$ control the pathway-ness of the retrieved signaling networks

In **??**, we've used the weighing $w_1(c)$ of a path c. If we develop the actual weights $w_1(p_0 \rightarrow ... \rightarrow p_n) = (1-\beta)^n \prod_{i=0}^{n-1} W^{\text{opt}}_{p_j,p_i}$, and thus increasing $\beta$ penalizes the longer paths: we retrieve only the shorter paths. On the other hand, when decreasing $\beta$ the step between short and long path contribution is leveled and we recover many more paths. Similarly, $\rho$ controls the number of paths we retrieve: the higher the value of $\rho$ the more paths we retrieve. We've studied the impact of $\beta$ and $\rho$ on the pathwayness of OBiWalk's outputed networks: we grid search their value and measure how close to a tree (directed acyclic graph) the networks are. The results are in agreement with the expected effect of each meta-parameter.

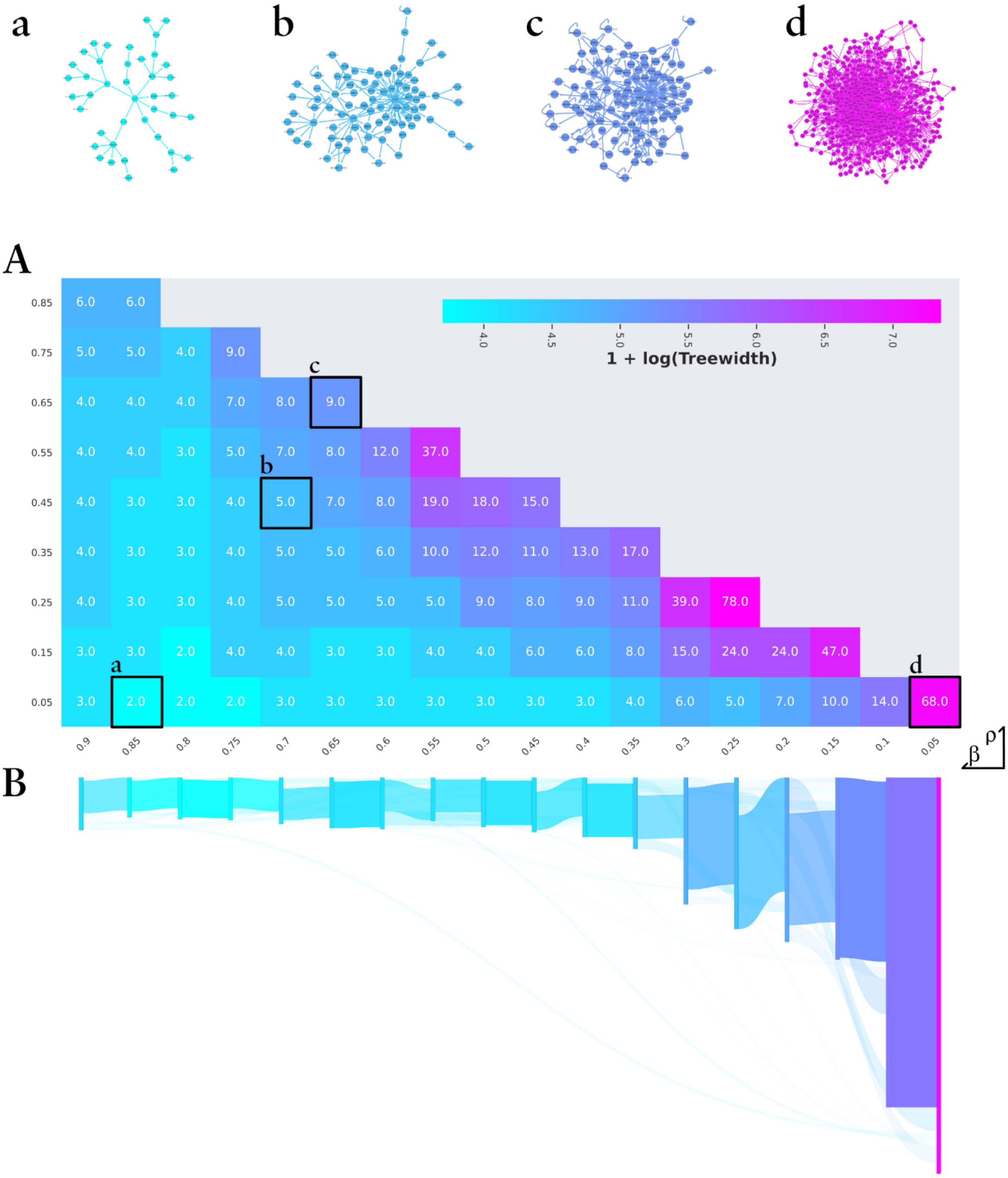


Figure 1: **A)** Heat-map for the treewidth of $G_{\text{path}}$ constructed for multiple values of $\beta$ (increasing right to left) and $\rho$ (increasing bottom to top), using the total criterion on data from HGF stimulation in the HPN-DREAM dataset. The missing half is either due to the path extraction exceeding our fixed time limit (>1min) or the treewidth computation exceeding our fixed time limit (>20min). **(a to d)** The $G_{\text{path}}$ for corresponding, annotated values of parameters. **B)** Alluvial plot showing the inclusion of vertices in successive $G_{\text{path}}$, corresponding to the bottom row of the heatmap. Note that each graph is acquired through a separate optimization procedure: the alluvial plot shows that the different runs are coherent in between themselves, a good sign for our implementation.

##### 1.2.3 The bias strength $\epsilon$: minimum criterion

We've found there is a "natural" value for the bias strength ($0 < \epsilon \leq 1$). The objective optimum, i.e the value of $f$ from **??** at the optimum, is a decreasing function of $\epsilon$. Therefore there is a value $\epsilon^*$, such that increasing the bias strength past $\epsilon^*$ does not improve the objective minimum. The argument supporting this claim is : given $\epsilon_1 < \epsilon_2$ then a solution $(v_1, W_1)$ associated with $\epsilon_1$ can be seen as a solution ($v_1$, $(1 - \frac{\epsilon_1}{\epsilon_2})W_{\text{rw}} + \frac{\epsilon_1}{\epsilon_2}W_1$) associated with $\epsilon_2$:

$$v_1 = \beta s + (1 - \beta) \left( (1 - \epsilon_2)W_{\text{rw}} + \epsilon_2 \left[ \left( 1 - \frac{\epsilon_1}{\epsilon_2} \right) W_{\text{rw}} + \frac{\epsilon_1}{\epsilon_2} W_1 \right] \right) v_1 \tag{8}$$

Therefore we can use a dichotomous search to efficiently find the minimal value $\epsilon^*$ such that the objective function is minimal. Typically, there is a strength of bias above which the optimal objective function value is 0.

#### 1.3 Path extractions

##### Computing the maximal path for all pairs of vertices

In $G = (\mathcal{P}, E)$ with a positive weighting $w$ such that $\forall e \in E,\ w(e) \leq 1$, and two vertices $x, y \in \mathcal{P}$, a path $c = (e_1, ..., e_m)$ from $x$ to $y$ is of maximal weight $w(c) = \prod\limits_{k=1}^{m} w(e_k)$ if it minimizes $-\log(w(c)) = \sum\limits_{k=1}^{m} -\log(w(e_k))$.

Therefore a maximal path from $x$ to $y$ for $w$, and its weight $< x, y >$, can be computed as a shortest path from $x$ to $y$ in our graph with a weighting $\bar{w}(e) = -\log(w(e)) \geq 0$, considering the length of a path as the sum of the weights $\bar{w}(e)$ of its edges and $< x, y > = \exp\left( -\sum\limits_{e} \bar{w}(e) \right)$.

##### Computing paths in the order of decreasing contributions

For a path $c$ from $p_i \in \mathcal{P}_a$ to $x \in \mathcal{P}$, for any path $c'$ from $x$ to $p_j \in \mathcal{P}^*$ we have :

$$w_1(cc') \leq w_1(c) \times \max_{p_j \in \mathcal{P}^*} < x, p_j > = \text{priority}(c)$$

We can therefore traverse the graph, beginning on the $p_i \in \mathcal{P}_a$, using weighting $w_1$ and $\text{priority}(c)$ to measure the proximity to the set of differentially phosphorylated proteins, alike the $A^*$ algorithm would do. Although we do not stop when finding the maximal weight path, we either stop when :

- For each $p_j \in \mathcal{P}^*$ we have found $c_1, ..., c_{n_j}$ which ends at $p_j$ such that $\sum\limits_{k=0}^{n_j} \beta s_{i_k} w_1(c_k) > \rho v_j$ where $c_k$ is a path beginning at $p_{i_k}$ and $\rho$ is the proportion of $v_j$ we want to explain. We call this the **total** stopping criterion.

- For each $p_j \in \mathcal{P}^*$ we have found $c_1, ..., c_{n_j}$ which ends at $p_j$ such that $\frac{\beta s_i w_1(c_{n_j})}{v_j} < \rho$ where $c_{n_j}$ is a path beginning at $p_i$ and $\rho$ is the minimal proportion of $v_j$ we want any path to explain (apart from $c_{n_j}$). We call this the **percent** stopping criterion.

#### Algorithm to retrieve paths

We suppose we have $\mathcal{P}_a$,$\mathcal{P}^*$,$G = (\mathcal{P}, E)$, defined as above. We use notations as they are defined above without ambiguity.

**Algorithm 1** Path extraction

```
function PATH(β,w_1,v,ρ)
    w̄ ← − log(w_1)
    for  p ∈ 𝒫*: do
        < ·, p >←SHORTEST_PATH_LENGTH_TO(p,w̄)
        < ·, p >← exp(− < ·, p >)
    end for
    for x ∈ 𝒫 do
        max <> (x) ← maximum of < x, p > with p ∈ 𝒫
    end for
    heap ←
    for p ∈ 𝒫_a do
        Push (β ∗ v[p], [p]) on heap with priority β ∗ v[p] ∗ max⟨⟩(p)
    end for
    S ← 𝒫*
    for p ∈ 𝒫 do
        pathsto(p) ← []
        cumsum(p) ← 0
    end for
    while |S| ≠ 0 and |h| ≠ 0 do
        Pop pathWeight and path from heap
        p the end point of path
        if p ∈ 𝒫* then
            add path to pathsto(p)
            add pathWeight to cumsum(p)
            if stopping p meets stopping criterion then
                remove p from S
            end if
        end if
        for e = (p, q) ∈ E do
            Push (pathWeight ∗ w_1(e), path + [q]) on heap with priority pathWeight ∗ w_1(e) ∗ max⟨⟩(q)
        end for
    end while
    return pathsto,cumsum
end function
```

Using this algorithm for each $p_j \in \mathcal{P}^*$, we retrieve a set of paths Path$(p_j)$.

Those are the paths in the network that contribute the most, up to a certain point controlled by the parameter $\rho$, to the activation of protein $p_j$ ( $v_j$ minimizes the objective function of the linear

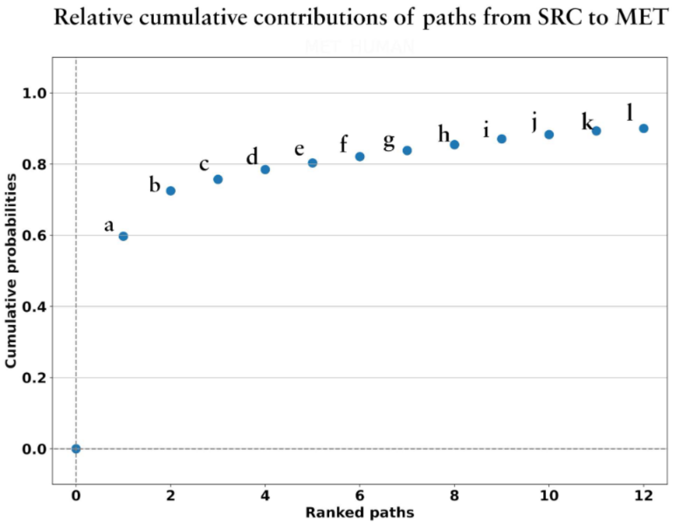


Figure 2: We ran the optimization with $\beta = 0.7$ and path extraction, using the contribution fraction $\rho = 0.9$, on the **OS+CIBN** T20-T0 dataset. The figure depicts the cumulative relative contributions of the extracted path as percentages. Here we talk about probabilities because these relative contributions correspond to the probability of having taken a path, knowing that we started at a activated protein and observing the signal on MET. **a** SRC→MET **b** SRC→TNS3→MET **c** SRC→MET→MET **d** SRC→VAV3→MET **e** SRC→SHC1→MET **f** SRC→ABL2→MET **g** SRC→PTPN11→MET **h** SRC→PLCG1→MET **i** SRC→CBL→MET **j** SRC→INPPL1→MET **k** SRC→RASA1→MET **l** SRC→TNS3→MET→MET

program and is thus “close” to the experimental phosphorylation intensity). For a given target we can decompose its normalized phosphorylation intensity (probability of the optimally biased random walk with restart to reach the target), into the contribution of each path leading from the source to this target. In Figure 2) we represent such decomposition and show the contribution of 12 paths to MET’s intensity value.

OBiWalk returns the graph $G_{\text{path}}$ induced by these sets of paths (the graph whose edges are part of a retrieved path). This should represent the signaling network underlying the specific signaling process we are modeling. It also provides the list of paths, to be filtered if need be.

#### 1.4 Optogenetic modulation of STAT-3-dependent genes analysed by RT-qPCR Analysis

MDCK cells expressing either OS+GFP-CAAX (OS condition) or OS+CIBN-GFP-CAAX (OS+CIBN condition) were serum-starved overnight and then exposed to light for 4 min every 10–12 h. Total RNA was extracted using the NucleoSpin RNA Kit (Macherey-Nagel), according to the manufacturer’s instructions. cDNA was synthesized from 1 $\mu g$ of total RNA using the High-Capacity cDNA Reverse

Transcription Kit (Thermo Fisher Scientific, Cat. No. 4368814), following the manufacturer's recommendations. Quantitative real-time PCR was performed using the iTaq Universal SYBR Green Supermix (Bio-Rad, Cat. No. 1725124). Amplification reactions were carried out in a final volume of 10 $\mu L$ and run on a Bio-Rad CFX384 Real-Time PCR Detection System under the following cycling conditions: an initial denaturation step at 95°C for 3 min, followed by 40 cycles of 95°C for 10 s and 60°C for 30 s. Relative expression levels of AJUBA, BRCA1, CCND1, CD9, CHD4, DDR1, EIF4G1, EPHA1, GATA3, PCDH1, PPP2CB, SDC1, TMED5, and ZNFX1 were quantified and normalized to HPRT expression. These known STAT-3-sensitive genes were chosen since theoretically expressed in wild-type MDCK cells ( based on 3 different transcriptomic public repository: ERR1899755, ERR1899757, ERR1899753). Changes in the expression of these genes were quantified on 3 technical replicates and experiments were reproduced 3 times independently. Modulation of their expression (by at least 20% up or down in comparison to unstimulated condition) or not (modulation expression below 20%) were quantified in response of both optogenetic regime of activation.

| Gene | Forward(5'-3') | Reverse(5'-3') |
| --- | --- | --- |
| CHD4 | CTCCTCTGTTGGCTCGTGTT | TCCTGAGGTGGCATCCCATA |
| CD9 | GACCAAGAGCATCTTTGA | CTCCAATCAGAATATAAACTCC |
| EIF4G1 | CGGGTGTTTGACTGGATAGAG | TCCTTCTGCTCATCACACAGG |
| HNRNPK | GGGTGGTAGTAGAGCTCGGA | TAGGCCATGAGATCCCCTCC |
| SDC1 | GAGGACGGAGTCTCCACTCA | GGCCGTGTTTTCCCCAGATA |
| CCND1 | AGTGTGATGCGGACTGTCTC | CGCACCCTCAAATGTTCACG |
| AJUBA | GCAACAAGTGCCTAGATGGC | CTCATCGCTCAGCTGCATCC |
| EPHA1 | ACTGTGAGCCCGGCTATGAAG | GCTCAGGTTTCGGGGAACT |
| GATA3 | TGTGCGAACTGTCAAACCAC | GGTTTCTGGTCTGGATGCCTT |
| ZNFX1 | AGGCTGAGGCCAGTGAAATC | TATTTGGCAGCACCTGTCGT |
| PCDH1 | AAACTCTCCACCTTCGTGCC | ACAGGTAGATCTCGCGCTTG |
| BRCA1 | CTGCCCAAGGAGTCTTCAGG | GCATGCTGCTAACATGAGCC |
| DDR1 | AGCGACCATCCTTTTCCCAG | GTGAAGGGTGGTCAGGACAG |
| PPP2CB | GCCAATGGTCTCACACTGGT | AACATGAGGCTCTCCACGAC |
| TMED5 | AGACATTCTGGAATCCATCAACA | TGTTTCGATCACGGGCTTCA |

Figure 3: Primers for STAT3 dependent genes

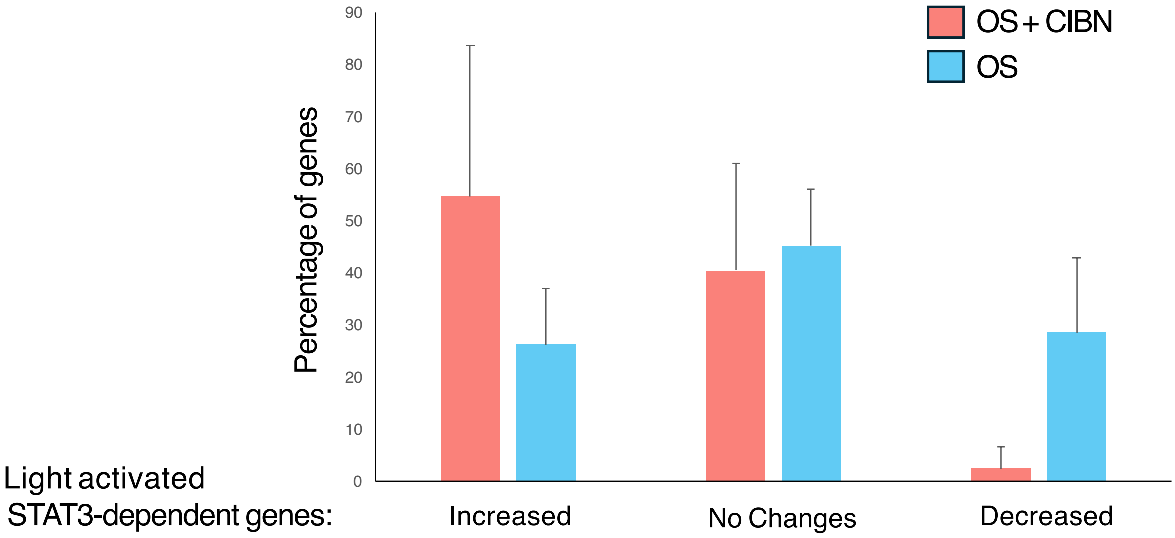


Figure 4: Modulation of the transcription of 15 STAT3-dependent genes (expressed at a basal levels in wild-type MDCK cells) quantified by qPCR downstream the activation of two optogenetic regime (OS alone or OS+CIBN). The variations of these genes were quantified and categorized into three groups: percentage of genes that present a minimal increase of 20% of their expression in response to light, percentage of genes that present a minimal decrease of 20% of their expression in response to light and percentage of genes that were insensitive to light (no changes). Starved MDCK cells expressing stably OS or OS+CIBN were stimulated for 10-12h activation before lysis and qPCR quantification (3 technical replicates per measurement, N=3).

### 2 Data

We describe here the procedure used to map to the human reference proteome. We detail the procedure to map from CANLF to HUMAN, as the optoSrc experiments were performed in MDCK cells while interaction information (SignorDB and in-house PPI) are built using experiments using human proteins. We also performed the same mapping from MOUSE to HUMAN proteome, as some lamellipodia/invadosome mass-spectrometry experiments were performed in mouse cells. The jupyter notebook performing the procedure and the data can be found on Github and Zenodo.

#### 2.1 Mapping of canine protein identifiers to human orthologs

The proteomics data were acquired on the Madin–Darby canine kidney (MDCK) cell line, of canine origin (*Canis lupus familiaris*, UniProt mnemonic CANLF), and identified against a canine protein database. Because most network resources and functional annotations are far more complete for human, each canine protein identifier was mapped to a human (HUMAN) ortholog. A large part of the canine identifiers reported in the MaxQuant output are unreviewed (TrEMBL) entries, many of which are obsolete or redundant and are not part of the current canine reference proteome, so they cannot be mapped directly through orthology databases. We therefore used a two-step procedure: each identifier was first re-assigned to entries of the canine reference proteome by sequence similarity (BLAST), and these reference entries were then mapped to human using the orthology relationships of PANTHER **?**. The procedure consists of the four steps described below and was implemented in Python using Biopython **?** and pandas.

##### 2.1.1 Retrieval of the protein sequences

All UniProtKB accessions listed in the `Majority protein IDs` column of the filtered MaxQuant output table were collected, after splitting entries listing several accessions on the `;` separator. This gave 2,034 unique identifiers. Their amino-acid sequences were retrieved in two passes:

1. from the complete set of canine UniProtKB entries (129,370 sequences), matching on the accession field of the FASTA header. This recovered 161 sequences;

2. for the 1,873 remaining identifiers, which are no longer active UniProtKB entries, from the canine UniParc archive (downloaded on 2022-11-18). Every UniParc record (UPI) carrying at least one UniProtKB cross-reference was indexed by each of its cross-referenced accessions (version suffix removed), and the sequence of the corresponding UPI was assigned to the identifier. This recovered 1,872 sequences.

The only identifier without a sequence was `optoSrc`, the optogenetic Src construct expressed in the cells, which is not a UniProt entry and was handled manually (see Section 2.1.3). The 2,033 retrieved sequences were written to a FASTA file used as the BLAST query.

##### 2.1.2 Mapping to the canine reference proteome by BLAST

The canine UniProt reference proteome (UP000002254) was formatted as a protein BLAST database (`makeblastdb -dbtype prot`). All retrieved sequences were then searched against it with `blastp` (BLAST+ **?**) using default parameters and XML output (`-outfmt 5`). For each query with at least one hit, we kept:

- the best-scoring hit, whatever its E-value; and

- every further hit whose first high-scoring segment pair has an E-value $< 10^{-70}$.

Hits are kept in BLAST rank order. The stringent E-value threshold keeps only near-identical reference entries, such as alternative entries for the same gene or closely related paralogs. Keeping the best hit unconditionally means that short or fragmentary sequences still get a candidate. As a quality check, we inspected the distribution of the fraction of positive positions over the alignment length of the retained hits. Each query identifier was then linked to the list of reference proteome entries it matched.

##### 2.1.3 Mapping to human orthologs with PANTHER

Pairwise orthology relationships between *C. lupus familiaris* and *H. sapiens* were taken from the PANTHER `AllOrthologs` table, downloaded in November 2022 and restricted to the CANLF–HUMAN pairs (`CANLF_HUMAN_all.tab`). Each row gives a canine and a human gene, identified by their UniProtKB accessions, together with the type of orthology relationship. From this table we built a dictionary linking each canine reference accession to its list of human orthologs and their orthology types (17,346 canine accessions).

For each query identifier, the BLAST hits retained in Section 2.1.2 were scanned in rank order, and the first hit with an entry in the PANTHER dictionary was used. When that canine reference protein had several human orthologs, the one annotated as *least diverged ortholog* (LDO) was chosen. If no LDO was available, the last ortholog listed was kept, and these cases were flagged for inspection. Identifiers none of whose hits had a PANTHER ortholog were reported as unmapped. The optogenetic construct `optoSrc` was assigned manually to human SRC (UniProtKB P12931).

##### 2.1.4 Annotation with the human FASTA headers

To produce a readable annotation, the human UniProtKB entries were retrieved from UniProt in FASTA format (download of 2022-12-14). Each human accession in the mapping table was associated with its UniProtKB entry name (e.g. `SRC_HUMAN`) and its full FASTA header, which contains the protein name, organism, gene name (`GN=`), protein existence level and sequence version. The final table (`CANLF2HUMAN_matches_annotated.tsv`) has, for each canine identifier, the matching human UniProtKB accession, entry name and FASTA header. Unmapped identifiers are left empty.

##### 2.1.5 Summary

Table 1 summarizes the outcome of each step. Of the 2,034 canine identifiers, 1,971 were mapped to a human ortholog, plus the manually curated `optoSrc`.

Table 1: Number of canine protein identifiers retained at each step of the CANLF→HUMAN mapping procedure.

| Step | Count |
| --- | ---: |
| Unique identifiers in `Majority protein IDs` **?** | 2,034 |
| sequence found in UniProtKB (CANLF) | 161 |
| sequence found in UniParc (CANLF) | 1,872 |
| no sequence (`optoSrc`, curated manually) | 1 |
| Identifiers mapped to a human ortholog (PANTHER) | 1,971 |
| Identifiers without human ortholog | 62 |

#### 2.2 Lists of differentially phosphorylated proteins

| Entry | ACC w\o _HUMAN | A5 - A0 | A20 - A0 | A20 - A5 |
| --- | --- | --- | --- | --- |
| E2RFE1 | ITB4 | 0.0 | -0.6511 | 0.0 |
| J9P969 | AHNAK | 0.0 | 0.0 | -0.9519 |
| E2QXI3 | AIMP1 | 0.0 | 1.0162 | 0.6392 |
| E2QVF9 | AIMP2 | 0.0 | 0.8868 | 0.0 |
| O46674 | AT2A2 | 0.0 | -0.8399 | 0.0 |
| F1P7P3 | CAZA1 | 0.0 | 0.0 | -0.8732 |
| J9NRU2 | CNOT9 | -1.6322 | -1.6478 | 0.0 |
| J9P7H5 | CTND1 | 0.0 | -1.0175 | 0.0 |
| E2QUR2 | SYEP | 0.0 | 0.96309 | 0.0 |
| F1P8K1 | HNRL2 | 0.0 | -0.8162 | 0.0 |
| E2RSP4 | SYK | 0.0 | 1.1973 | 0.6690 |
| Q75ZY9 | MET | 0.0 | -1.2491 | -0.8327 |
| F6XNH4 | C1TC | 0.0 | -1.0002 | 0.0 |
| F1PH90 | C1TM | 0.0 | -1.0774 | 0.0 |
| E2RQV7 | NOP58 | 0.0 | -1.2496 | 0.0 |
| E2RAA7 | P2R3A | 0.0 | 0.0 | 1.5929 |
| F6V0G0 | PRC2B | 0.0 | 1.2116 | 1.2752 |
| E2QRR5 | SYRC | 0.0 | 0.8999 | 0.5824 |
| F1Q070 | SHRM2 | 0.0 | 1.2648 | 0.0 |
| E2QTQ8 | SQOR | 0.0 | -1.3767 | 0.0 |
| F1PGP2 | A0A2R8YFR7 | 2.7496 | 3.1521 | 0.0 |
| F1PK38 | PRAG1 | 1. | 1.1445 | 0.0 |
| J9NRN4 | EF1A1 | 0.0 | 1.6452 | 1.7220 |
| E2RDL8 | SF3A1 | 0.0 | -0.7462 | 0.0 |
| E2RCF9 | PCBP2 | 0.0 | 0.0 | -1.8001 |
| J9P4U8 | CYBP | -2.1488 | -1.5403 | 0.0 |
| J9NXZ8 | KRI1 | 0.0 | 1.7224 | 0.0 |
| J9P7I4 | PUR2 | 0.0 | 0.0 | -1.5017 |
| E2RQV6 | SRRT | -1.6884 | 0.0 1.6529 | |
| E2QX84 | HSP72 | 0.0 | -0.7396 | 0.0 |
| F6V1U9 | MCM4 | 0.0 | 0.0 | -1.4125 |
| E2RGA2 | PESC | 0.0 | 3.1187 | 0.0 |
| F6UT09 | SI1L1 | 1.8141 | 2.2372 | 0.0 |
| F1P945 | ASAP2 | 2.3829 | 2.1074 | 0.0 |
| J9P504 | IF2P | 0.0 | 0.0 | -1.4694 |
| Q8MJ46 | PP1G | 0.0 | 0.0 | -0.8958 |
| E2QV07 | SMC1A | 0.0 | 0.0 | -1.1768 |
| E2QXB0 | ARAP3 | 1.6218 | 1.8446 | 0.0 |
| F6XPP6 | GOGB1 | 0.0 | -0.7009 | 0.0 |
| F1PX75 | 2AAA | -1.9928 | -2.0739 | 0.0 |
| Q2KM13 | E2AK2 | 0.0 | -1.4257 | 0.0 |
| F1PLQ3 | CP20A | 0.0 | 0.0 | -1.2015 |
| F1PC09 | RBGP1 | 0.0 | -1.5921 | -1.4188 |
| E2R0A6 | RL28 | 0.0 | 1.1277 | 1.3848 |
| E2R4V5 | TACC1 | -2.5523 | -1.7525 | 0.0 |

Table 2: Differentially phosphorylated proteins in the OS activation mode

| Entry | ACC w\o _HUMAN | B5 – B0 | B20 – B0 | B20 – B5 |
| --- | --- | --- | --- | --- |
| E2QXI3 | AIMP1 | 0.7073 | 0.7664 | 0.0 |
| E2R9A2 | COPB | 0.0 | -1.3161 | -1.2775 |
| E2QUR2 | SYEP | 0.0 | 0.8689 | 0.6110 |
| E2RH59 | GNPI2 | 0.0 | -1.5256 | 0.0 |
| E2RSP4 | SYK | 0.0 | 0.9876 | 0.0 |
| E2RS52 | SKT | 0.0 | 0.9385 | 0.0 |
| F6XD28 | SYMC | 0.0 | 0.7510 | 0.9580 |
| Q75ZY9 | MET | 0.0 | -1.0911 | -0.8486 |
| F6XNH4 | C1TC | 0.0 | -0.7464 | 0.0 |
| J9NUL0 | MYO1C | 0.0 | 0.0 | 0.6887 |
| F6V0G0 | PRC2B | 0.0 | 1.2911 | 0.0 |
| E2QRQ8 | SYQ | 0.0 | 0.0 | 1.2007 |
| E2QRR5 | SYRC | 0.0 | 0.7300 | 0.0 |
| F1Q070 | SHRM2 | 1.2523 | 1.6712 | 0.0 |
| E2RL77 | TENS1 | 1.0644 | 1.1636 | 0.0 |
| F1PGP2 | A0A2R8YFR7 | 2.9011 | 3.2974 | 0.0 |
| F1P9X8 | BCAR1 | 2.6503 | 2.4588 | 0.0 |
| F1PK38 | PRAG1 | 1.5515 | 1.9922 | 0.0 |
| E2R2N2 | MK01 | 1.1429 | 1.0745 | 0.0 |
| F1PUT6 | PAXI | 2.5872 | 1.4966 | 0.0 |
| J9P197 | SI1L3 | 0.0 | 1.3538 | 0.0 |
| E2RLB4 | ABCF2 | 0.0 | 0.0 | -1.1290 |
| E2R8S0 | RIOK2 | 0.0 | 0.0 | -1.3429 |
| E2RN80 | CCNK | 0.0 | 0.0 | -1.7188 |
| F1PKV5 | VGFR1 | 0.0 | 0.0 | 0.9245 |
| F6XZ19 | ZFR | 0.0 | -0.7801 | 0.0 |
| F1PQ78 | TENS3 | 2.4568 | 2.8393 | 0.0 |
| F1P945 | ASAP2 | 3.5170 | 3.9434 | 0.0 |
| F1PFJ7 | MORC3 | -0.8197 | 0.0 | 0.0 |
| E2R7R9 | PGAM5 | 0.0 | 1.0035 | 1.4272 |
| F1PWR0 | BACH | 0.0 | -2.5836 | -1.5958 |
| J9NXE3 | PARP1 | -1.3988 | 0.0 | 0.0 |
| F1PPN1 | SAFB2 | 0.0 | -1.0689 | 0.0 |
| F1PLQ3 | CP20A | -1.4097 | 0.0 | 1.4574 |
| F1PJY9 | GTPB4 | 0.9198 | 0.0 | 0.0 |
| E2QUR8 | MYO6 | -1.7814 | -1.7697 | 0.0 |
| E2RFT3 | – | -1.7848 | 0.0 | 1.5916 |
| E2QX93 | PCDH1 | 0.0 | 0.0 | 1.7638 |
| J9NVM6 | RL18A | 0.0 | 0.0 | 1.0479 |
| E2RBW1 | GMPR2 | -2.2598 | 0.0 | 2.1106 |
| F1PC09 | RBGP1 | 0.0 | -2.0918 | -1.6304 |
| J9NRP8 | TWF1 | -1.2475 | -1.0430 | 0.0 |
| F1PLA1 | LTBP1 | 0.0 | -1.2567 | 0.0 |
| E2R0A6 | RL28 | 1.1944 | 0.0 | -1.2704 |
| E2R4V5 | TACC1 | 0.0 | 0.0 | 1.5670 |

Table 3: Differentially phosphorylated proteins in the OS+CIBN activation mode

#### 2.3 Prior Knowledge Networks for the optoSRC experiments

The prior knowledge networks can be found here: https://doi.org/10.5281/zenodo.24980879

#### 2.4 Extracted paths for the optoSRC experiments

The edge lists, as well as the graphML format, for the OBiWalk networks (Figure 3 in the main text) are deposited on Zenodo: https://doi.org/10.5281/zenodo.25489511 . These cover the 4 experimental setup (OS T5min-T0, OS T20min-T0, OS+CIBN T5min-T0, OS+CIBN T20min-T0).
